# Sustained Systemic LPS Exposure Induces Sex-Divergent Immune Responses but Not Knee Joint Degeneration

**DOI:** 10.64898/2026.12.01.770508

**Authors:** Kajetana Bevc, Marina Fonti, David Fercher, Goncalo Barreto, Marcy Zenobi-Wong, Shipin Zhang

## Abstract

**Background:** Lipopolysaccharide (LPS), or endotoxin, induces low-grade systemic inflammation and is implicated in the pathogenesis of metabolic osteoarthritis (OA). How sustained endotoxin exposure propagates from circulation through immune organs to the knee, and whether this trajectory differs by sex, remains unclear.

**Methods:** Six-month-old male and female Wistar rats received continuous subcutaneous LPS infusion at three dose levels for 4 weeks and were monitored for 10 weeks. Peripheral blood was sampled longitudinally for immunophenotyping. Spleens, synovial fluid (SF), and knee joints were collected for various assays at study endpoint.

**Results:** In peripheral blood, LPS induced a transient innate immune activation. Classical monocyte populations were elevated within the first week of infusion and returned to control levels within 2 – 3 weeks despite continued LPS exposure. The CD8^+^ T cell population declined in both sexes, but at different timing. In males, this reduction began during LPS infusion and persisted after LPS delivery ceased, whereas in females it was observed near the end of the study. Splenic immune cell populations at the study endpoint showed trends consistent with those in the blood. LPS was detected in the synovial fluid and synovium, confirming that circulating endotoxin reaches the joint; yet no synovitis or cartilage degeneration was observed at any dose in either sex.

**Conclusion:** Sustained systemic LPS exposure is biologically active, inducing self-limited innate immune activation and prolonged, sex-dependent lymphocyte perturbations, but doesn’t disrupt the homeostasis of healthy adult rat knees. Our findings do not support circulating LPS as an independent initiator of OA.

## 1 Introduction

Lipopolysaccharide (LPS), or endotoxin, is a well-characterised pathogen-associated molecular pattern (PAMP) found on the outer membrane of most Gram-negative bacteria. Structurally, LPS consists of three regions: O-antigen, core and lipid A tail ^1,2^. The immunogenicity of LPS is lipid A-dependent and varies among bacterial serotypes and species ^3–5^. Lipid A binds to Toll-like receptor (TLR)-4 on mammalian cell membranes and activates nuclear factor kappa-light-chain enhancer of activated B cells (NF-κB) signalling and downstream inflammatory cascades^6^. In both human and murine endotoxemia experiments, LPS triggers a rapid immune response characterised by neutrophil activation, transient monocytopenia and lymphocyte reduction ^7–9^. Concurrently, pro-inflammatory cytokines such as interleukin (IL)-1β, IL-6, and tumour necrosis factor (TNF)-α peak within hours of LPS exposure ^8^. An acute and large amount of LPS (50–100-fold higher than normal baseline ^10^) observed in sepsis often leads to fever, hyperinflammation, weight loss, acute organ injuries and potentially death ^11–13^. Sustained low-level elevation of circulating LPS (roughly 2–3-fold higher than normal baseline ^14^), plausibly arising from increased intestinal permeability associated with obesity or unhealthy diet, is sufficient to sustain chronic low-grade inflammation ^14–16^ and is implicated in osteoarthritis (OA) progression via a proposed gut-joint axis ^17–19^.

OA of the synovial joint is a chronic degenerative disease ^20^ that affects over 500 million people globally ^21^ and is a leading cause of disability worldwide ^22^. It is a highly heterogeneous disease with several widely accepted risk factors, including joint trauma, ageing, obesity and female biological sex ^23–25^. However, the pathophysiological mechanisms underlying OA remain unclear. Emerging evidence suggests that OA can be stratified into several pathological phenotypes or molecular endotypes ^26,27^. Among these, the inflammatory endotype is the best described ^28,29^. LPS is thought to exacerbate OA by promoting low-grade inflammation ^17,30^. In patients with knee OA serum LPS concentrations are associated with synovial macrophage activation and osteophyte severity ^30^. However, the causation between circulating LPS and OA has not been established.

Several *in vivo* approaches have been deployed to study the role of circulating LPS in OA. Researchers have used a high-fat/high-sucrose (HF/HS) diet-induced obesity model to study a metabolic subtype of OA. In rodents, an HF/HS diet leads to a series of events, including weight gain, systemic inflammation, altered adipokines, and increased circulating LPS levels ^31–34^. Thus, it is difficult to isolate the effect of LPS from other OA risk factors in this model. A single intraperitoneal (i.p.) injection of LPS in mice at 1 mg/kg body mass has been shown to exacerbate posttraumatic knee OA ^35,36^. However, i.p. injection of LPS at this dose induces fever and reduced locomotor activity ^37,38^, indicating that this model reproduces an acute LPS burden related to sepsis rather than chronic metabolic endotoxemia. Chronic infusion via an osmotic pump delivers LPS at a sustained low rate, and has been used to model low-grade inflammation in neurological disorders ^39,40^, hypertriglyceridemia ^15^ and bone ^41^, but has not been characterised in the context of knee joint degeneration.

In this study, we characterised the effect of continuous LPS infusion across a 16-fold dose range (18, 75 and 300 µg/kg/day) in skeletally mature (6-month-old) male and female Wistar rats. We hypothesised that sustained endotoxemia would induce a dose-dependent systemic immune response that propagates to the knee joint. To test this hypothesis, we combined longitudinal immunophenotyping of peripheral blood over 10 weeks with end-point splenic cell profiling. We also examined whether LPS could reach the knee joint, disrupt local joint homeostasis, and contribute to cartilage damage. Through this multidimensional approach, we show that continuous LPS exposure induces self-limited monocyte activation and sex-divergent lymphocyte kinetics without disrupting knee joint homeostasis. This study provided a sex-stratified characterisation of systemic LPS infusion and offers a practical methodological starting point for future investigations exploring the gut-joint axis and metabolic endotoxemia.

## 2 Methods

### 2.1 LPS serotype selection

The bioactivity of LPS from Escherichia coli (E. coli) serotype O55:B5 (Invivogen, USA), O26:B6 (Sigma-Aldrich), and O127:B8 (Sigma-Aldrich) was evaluated *in vitro* as previously described ^42^. Briefly, human monocytic leukaemia reporter cell line THP1-Dual-MD2-CD14-TLR4 cells (Invivogen) were stimulated with 1, 5, 10, 50 or 100 ng/ml of B5, B6 and B8 LPS for 24 h, and the LPS-induced nuclear factor kappa-light-chain-enhancer of activated B cells (NF-κB) activation was quantified by QUANTI-Blue™ (Invivogen), following the manufacturer’s instructions.

### 2.2 Animal experiment

The animal study was approved by the Veterinary Office of the Canton Zürich (License No. ZH158/2021) and conducted in accordance with ARRIVE guidelines. Twelve male and twelve female Wistar rats (6 months old; specific and opportunistic pathogen-free (SOPF), Janvier Labs, Le Genest-Saint-Isle, France) with a mean body mass of 561 ± 42 g (range: 488 – 617 g) for males and 287 ± 33 g (range: 226 – 353 g) for females were included in this study. Animals were housed in groups of 2 in individually ventilated cages under standard conditions (21± 3 °C and 12/12h light–dark cycle) in a SOPF laboratory animal facility, with *ad libitum* access to acidified tap water (pH 2.5-3.0) and standard laboratory rodent diet (KLIBA NAFAG, Kaiseraugst, Switzerland). Animals were acclimatised for 2 weeks before allocation to study groups. Each animal represents one experimental unit.

### 2.3 Subcutaneous LPS infusion

Animals were allocated by block randomisation method ^43^ to a control group (Control) or one of the three LPS dose groups (Low, Mid and High) with 3 males and 3 females per group (Figure 1). The Control group comprised, per sex, one animal implanted with a saline-filled pump and two naïve animals that underwent no surgery. The high dose (300 µg/kg/day) was derived from the literature ^15^. The mid dose (75 µg/kg/day) and the low dose (18 µg/kg/day) were 4- and 16-fold lower than the high dose, respectively. Osmotic pumps (Alzet 2ML4, DURECT Corporation, Cupertino, California, USA, 2 mL reservoir volume, 28-day constant continuous delivery at 57 µl/day pumping rate) were filled with 0.9% sodium chloride (NaCl) (B.Braun, Hesse, Germany) with or without LPS. The LPS concentration in each 2 ml pump was individualised to each animal, calculated as the target dose (µg/kg/day) × body mass (kg) ÷ pumping rate (57 µl/day).

**Figure 1.**
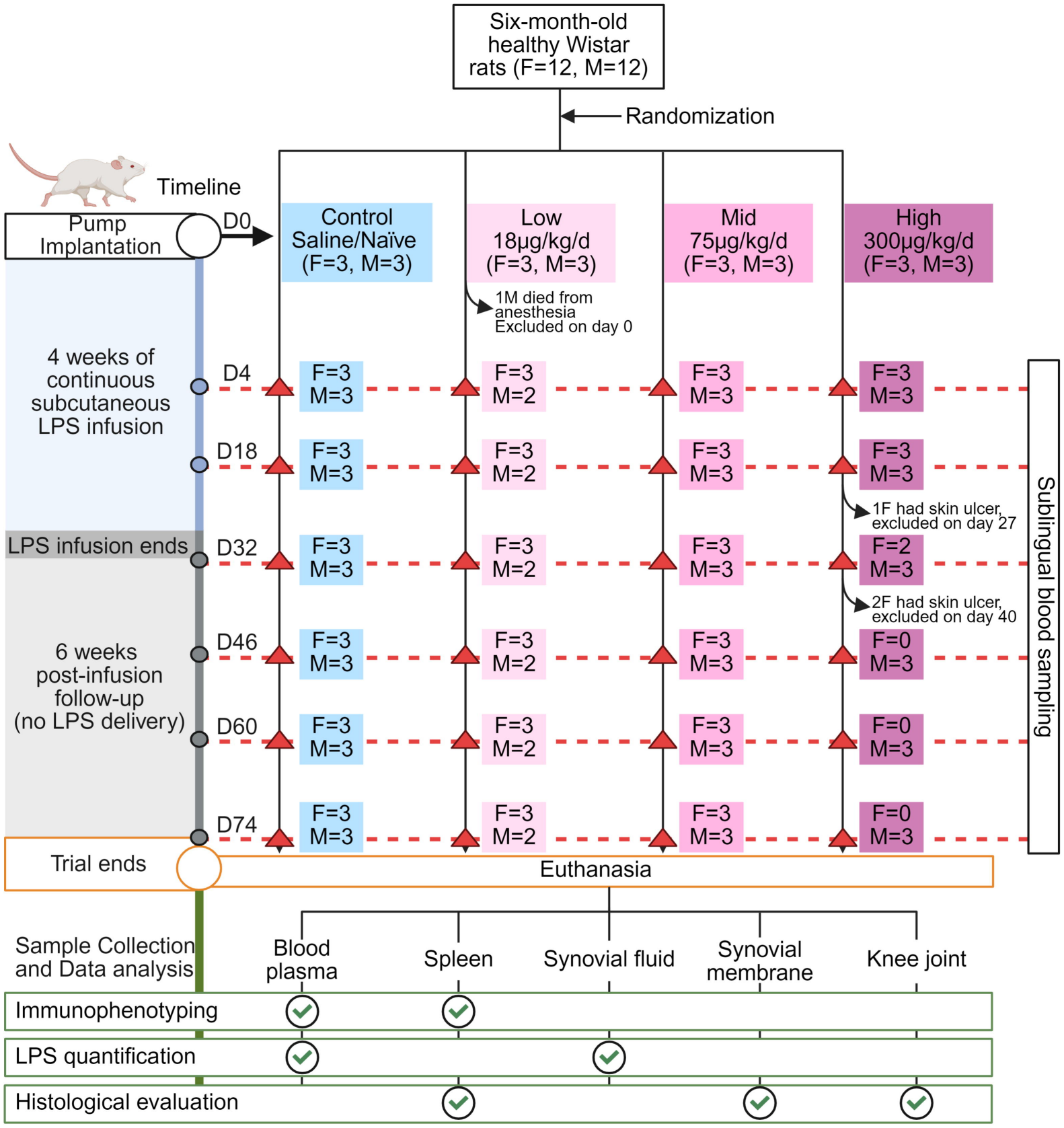
Experimental design and animal exclusions. Six-month-old Wistar rats (12 females, 12 males) were randomised to Control (one saline-filled osmotic pump and two naïve animals per sex), Low (18 µg/kg/day), Mid (75 µg/kg/day) or High (300 µg/kg/day) LPS groups (three per sex per group). LPS was delivered by subcutaneous osmotic pump for 4 weeks, followed by 6 weeks of post-infusion follow-up. One Low-group male died during anaesthesia induction on day 0; the three High-group females were excluded from day 27 (n = 1) and day 40 (n = 2) after developing skin ulceration at the pump site. Blood was collected from the sublingual vein on days 4, 18, 32, 46, 60 and 74 as indicated by the red triangles. Spleen, synovial fluid, synovial membrane, and knee joints were collected post-mortem for analysis. The number of animals per sex per group used for each analysis at each time point is stated. F: female; M: male.

For the pump implantation, animals were anaesthetised with 2.5% isoflurane and received meloxicam (2 mg/kg, subcutaneous injection (s.c.), METACAM®, Boehringer Ingelheim, Ingelheim am Rhein, Germany) as pre-operative analgesia. A subcutaneous pocket was created by making an approximately 1.5 cm skin incision in the thoracolumbar area, followed by blunt dissection through the fatty tissue layer. Afterwards, the pump was inserted into the subcutaneous pocket, and the incision was closed with surgical staples and covered with wound dressing spray. Surgical staples were removed on day 6 after the surgery. Animals were monitored for 10 weeks, including a 4-week LPS infusion period and a 6-week post-infusion follow-up. Pumps remained *in situ* throughout the study. According to the manufacturer, residual solution may continue to be released at an uncontrolled rate after the consistent 28-day delivery period.

To assess the bioactivity of LPS released from the pump over time, pumps loaded with LPS were submerged in 40ml saline and incubated at 37°C for 74 days, allowing LPS to be released from the pump into the saline over time (pump LPS). An equivalent amount of LPS in saline in a Falcon tube was also incubated at 37°C for 74 days and served as free LPS controls (free LPS). At 4, 18, 32, 46, 60, and 74 days, 50 µl of each solution was collected and diluted to 50 ng/ml for THP-1 cell stimulation and NF-kB measurement, as described in section 2.1. Freshly prepared LPS and saline without LPS served as positive (Fresh LPS) and negative (No LPS) controls.

### 2.4 Adverse events and exclusion criteria

One male animal assigned to the Low group died during isoflurane induction before pump implantation and was excluded from the study on day 0. All three females in the High LPS group developed skin ulceration at the pump site. On veterinary advice, the first affected animal, which developed skin ulceration on day 27, received meloxicam treatment (2 mg/kg s.c. once daily for five consecutive days). As the ulceration did not improve, the animal was euthanised on day 32. The other two females from the High group developed ulceration on day 40 and were euthanised on the same day. We excluded these three females from the study on the day they developed skin ulceration. Samples collected before the onset of ulceration were retained and included in the data analysis. All four animals described above (1 male and 3 females) were excluded from this study’s endpoint analysis (Figure 1). The endpoint data from the three excluded High group females, formed part of a previous report of synovial LPS and fibronectin by K. Bevc, et al ^42^. In addition, the synovial fluid LPS measurement, Krenn’s synovitis scores and cartilage degeneration score from the female controls were included in both studies.

### 2.5 Sample collection

#### 2.5.1 Longitudinal blood collection

Blood (0.5–0.7 ml) was collected without prior fasting from the sublingual vein of anaesthetised animals on days 4, 18, 32, 46, 60 and 74 into BD Vacutainer® ethylenediaminetetraacetic Acid (EDTA) tubes (BD Biosciences, NJ, USA). Immediately after collection, the whole blood was diluted with an equal amount of Dulbecco’s Modified Eagle Medium (DMEM) (Thermo Fisher Scientific, MA, USA) with 2% fetal bovine serum (FBS, Thermo Fisher Scientific), layered on top of Lymphoprep™ (STEMCELL Technologies, Vancouver, Canada), and centrifuged at room temperature for 30 minutes to separate plasma, leukocytes and erythrocytes/granulocytes. The erythrocytes/granulocyte layer was not collected and therefore the cells from this fraction were not subsequently analysed. Leukocytes were collected and cryopreserved in recovery medium (Thermo Fisher Scientific) and stored in liquid nitrogen until flow cytometry analysis. Plasma was stored at −80°C until analysis.

#### 2.5.2 Endpoint tissue collection

On day 74, or at the humane endpoints, animals were euthanised by carbon dioxide overdose. Spleens were collected and their wet weights were recorded. One quarter of the spleen was fixed in 4% paraformaldehyde (PFA) for histology, and the remaining three quarters were mechanically dissociated through a 70 µm cell strainer, erythrocyte-lysed using RBC lysis buffer (Biolegend, CA, USA), and prepared for flow cytometry analysis. Synovial fluid (SF) was collected by lavage of the knee joint with 100 µl of 0.9% NaCl, gently rotating the knee to mix saline with synovial fluid, and aspirating approximately 90 – 100 µl of the fluid per knee. SF from the left and right knees were pooled to represent one animal. Lastly, the knee synovial membrane, distal femur and tibia were collected and fixed in 4% PFA ^44^.

### 2.6 Sample analysis

#### 2.6.1 Flow cytometry analysis

The flow cytometry analysis was performed as previously described ^45^. In brief, peripheral immune cells and splenic cells were washed and resuspended in FACS buffer containing phosphate-buffered saline (PBS, Thermo Fisher Scientific), 200 U/ml DNase (STEMCELL), 2 mM EDTA, and 0.5% (w/v) bovine serum albumin (BSA). The cells were incubated for 10 min at RT with anti-CD32 Fc block (#550270, Clone: D34-485, BD Biosciences), washed with FACS buffer, stained for 30 min at 4°C with a panel of antibodies (Supplementary Table 1), washed with PBS and stained for 10 min at room temperature with Zombie NIR^TM^ fixable viability dye (BioLegend, California, USA) prepared in PBS, washed with PBS before fixation with 4% PFA for 10 min at RT. The cells were then washed and resuspended in FACS buffer and analysed on a BD FACSymphony™ A5 flow cytometer (BD Biosciences). The data were analysed with FlowJo v10 (BD Biosciences). The gating strategy was adapted from the literature ^44,46^, and is shown in Supplementary Figure 1 and 2.

**Figure 2.**
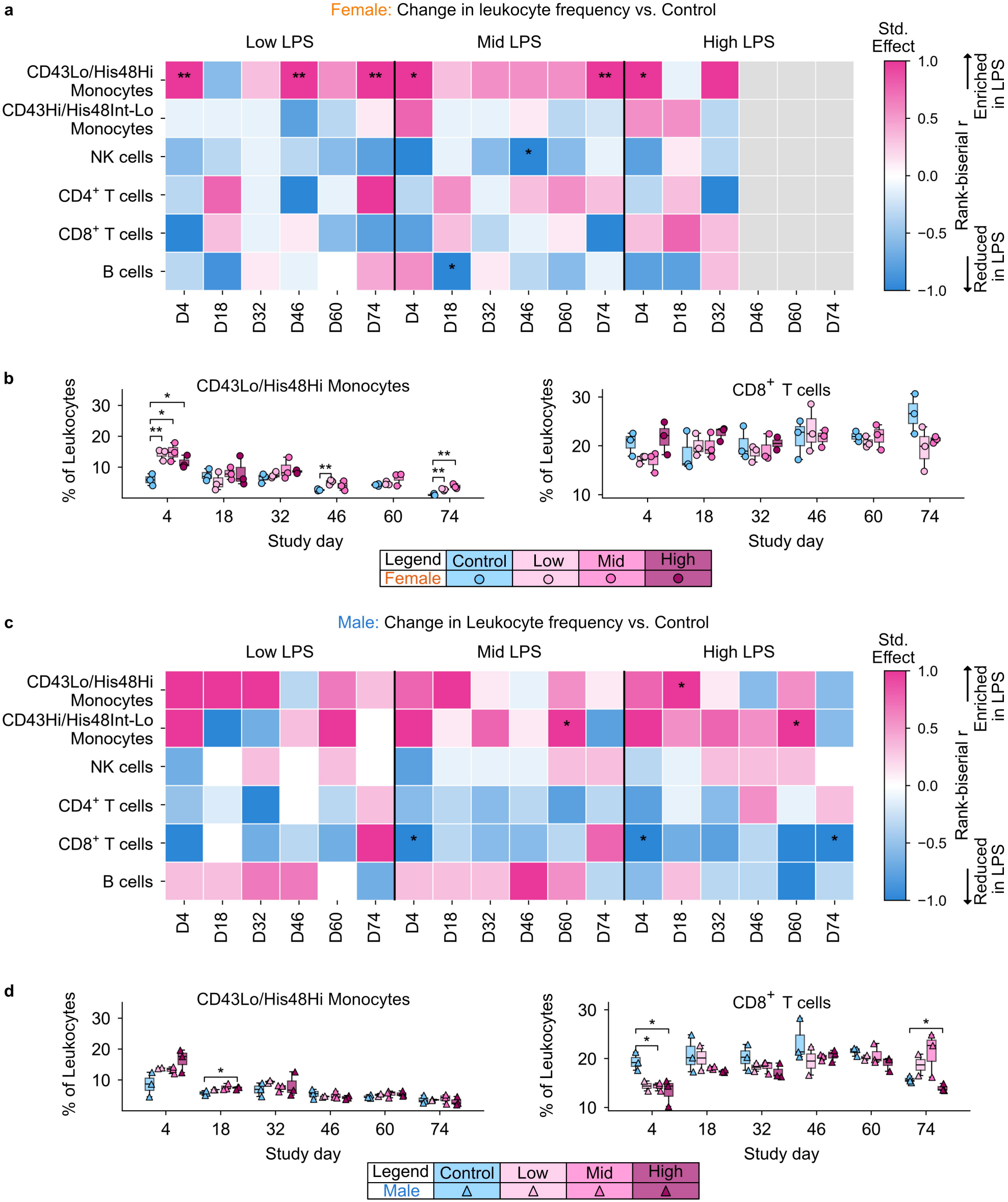
Effects of low, mid and high doses of LPS on circulating leukocyte populations in female and male rats. In female rats, (a) standardised effect of each LPS dose relative to control for each leukocyte population at each sampling day. Effect size was calculated with rank-biserial r and ranges from −1 to 1. All High group females were euthanised before day 46. Grey cells in the female High group at days 46, 60 and 74 indicate that no data were available from this group at these time points. (b) Frequency of CD43Lo/His48Hi classical monocytes and CD8+ T cells among total circulating leukocytes over time in females. In male rats, (c) standardised effect of each LPS dose relative to control for each leukocyte population at each sampling day. Effect size was calculated with rank-biserial r and ranges from −1 to 1. (d) Frequency of CD43Lo/His48Hi classical monocytes and CD8+ T cells among total circulating leukocytes over time in male rats. Box plots show median and interquartile range, whiskers extend to the most extreme values within 1.5 × the interquartile range, and symbols are individual animals (circles, female; triangles, male). Control, n = 3 per sex; Low, n = 3 females and 2 males; Mid, n = 3 per sex; High, n = 3 for males. For females n = 3 on day 4 and 18, n = 2 on day 32, and n = 0 on day 46, 60 and 74. Each dose was compared with the sex-matched control by Student’s or Welch’s t-test or Mann-Whitney U test, depending on the data distribution; \**P* < 0.05, \*\**P* < 0.01.

#### 2.6.2 LPS quantification

LPS concentrations in plasma and SF were measured by limulus amebocyte lysate (LAL) assay using Pierce^TM^ Chromogenic Endotoxin Quant kit (Thermo Fisher Scientific). Plasma was diluted 50-fold in endotoxin-free water, and SF samples were undiluted. Both were heat-shocked at 70°C for 15min, according to the manufacturer’s instructions. Results are reported in EU/ml.

For the LPS spike recovery rate, exogenous LPS (1000 ng/ml) was added to plasma obtained from healthy male and female rats (n = 3 per sex) and incubated for 24 hours at 37°C. The LPS endotoxin concentration of the LPS solution, LPS-spiked plasma and unspiked plasma was measured by LAL assay. The LPS spike recovery rate was calculated as ((LPS-spiked sample result – unspiked sample result) x 100%)/LPS added ^30,42^.

#### 2.6.3 Histology and immunofluorescence staining

Spleens, joint capsules, distal femurs and tibias were fixed in 4% PFA at room temperature for 1 week. Joint capsules, distal femurs, and tibias were decalcified in an aqueous 10% ammonium EDTA (NH4-EDTA) solution (joint capsule: 10 days; femur/tibia: 3 weeks). The tissues were dehydrated and paraffinized on a Milestone Logos J device (Milestone, Italy) and embedded in paraffin blocks. Transverse sections of spleen and joint capsules, and coronal sections of distal femurs and tibias were cut at 5 µm using a rotary microtome (Microm, Thermo Fisher Scientific). Spleen and joint capsule sections were stained for haematoxylin and eosin (H&E) as previously described ^44^. Distal femur and tibia sections were deparaffinised, rehydrated, and stained with 0.04% (w/v) Toluidine blue (TB) (Sigma, USA) for 10 min and counterstained with 0.5% (w/v) Fast Green for 5 min. Finally, sections were dehydrated through 95% and 100% ethanol, cleared in xylene, and mounted with xylene-based mounting media. The H&E- and TB-stained sections were scanned with a Pannoramic 250 slide scanner (3DHistech, Budapest, Hungary).

Immunofluorescence (IF) staining was performed to detect LPS lipid A in synovial membrane. Briefly, the joint capsule sections were deparaffinized, rehydrated to PBS, and heated in pH6.0 sodium citrate buffer at 60°C for 60 min for antigen retrieval, followed by overnight incubation with lipid A LPS antibody (NB100-64484, Novus Biologics, USA, 1:200 dilution) at 4°C and 1 hour of incubation with secondary antibody anti-goat AF488 (A-11055, Invitrogen, USA, 1:500, 4 µg/mL for all tissues) and DAPI (1:1000, Thermo-Fisher, USA) at room temperature ^42^. Stained sections were imaged with a Leica SP8 confocal microscope (Leica Microsystems, Wetzlar, Germany).

#### 2.6.4 Image analysis and histopathological grading

The whole spleen cross-section H&E images were processed with a custom Python pipeline. White pulp (including the marginal zone) and red pulp were segmented automatically by colour thresholding, with parameters calibrated against one representative manually annotated reference section. The white-to-red pulp area ratio was calculated per animal.

Synovitis was graded on H&E-stained joint capsules using Krenn’s synovitis score to assess the lining layer hyperplasia, immune cell infiltration and stromal cell density ^47^. Histopathological grading of cartilage was performed using the “Cartilage degeneration score (CDS)” described in the OARSI histopathology initiative ^48^ in four regions (medial and lateral femoral condyle, medial and lateral tibial plateau). Scorings were performed by three blinded observers. Inter-observer agreement for Krenn’s synovitis score was 0.798, and for CDS, 0.792.

### 2.7 Statistical analysis

As this was an exploratory characterisation study, no prior estimate of the effect size of chronic LPS infusion was available for sample size calculation. Three animals per group per sex were used, consistent with previous literature ^35^. Additionally, this small sample size was chosen in accordance with the 3Rs principle of refinement (alleviating pain and distress). We used a small cohort to serve as a feasibility test to identify unexpected adverse effects of chronic LPS infusion before exposing a larger cohort. Each animal was treated as one experimental unit for all outcomes. Unless otherwise stated, data are presented as individual values with box plots (median, interquartile range, and whiskers extend to the most extreme values within 1.5 × the interquartile range). The statistical significance level was set at *P* < 0.05.

For *in vivo* sample analysis, male and female animals were analysed separately. Pairwise comparisons were performed between each LPS dose and control or between the pooled LPS doses and controls. Pooling of three LPS dose groups was justified by the absence of an ordered dose trend among LPS groups by the Jonckheere-Terpstra test and absence of differences between doses by inter-group pairwise comparisons. The normality of each dataset was assessed by the Shapiro-Wilk test. Where both groups met the normality assumption, Levene’s test was used to evaluate equality of variance. Student’s t-test was applied where variances were equal, and Welch’s t-test where they were unequal, with the mean difference and its 95% confidence interval (CI, t distribution) and Cohen’s d reported as effect sizes. For groups that failed normality tests or for groups with ordinal outcomes (Krenn’s synovitis score and cartilage degeneration score), the Mann-Whitney U test was used, with the Hodges-Lehmann location shift estimate (HL, approximately 95% CI from 2000 bootstrap resamples) and the rank-biserial correlation (r_rb) reported as effect sizes. Longitudinal blood immune population and plasma LPS changes were analysed by locally weighted scatterplot smoothing (LOWESS) ^49^ with smoothing fraction 0.65. The difference between the LPS-pooled and control groups and the approximately 95% CI (from 1000 bootstrap resamples) were calculated. All *in vivo* sample analyses were performed in Python (version 3.13.14; SciPy 1.18.1, Statsmodels 0.15.0, NumPy 2.5.4 and Pandas 3.0.6). Figures were generated with Matplotlib (version 3.11.2). A large language model (Claude, Anthropic) was used to assist in developing the Python code for statistical analysis and graph plotting. All code was verified by the authors. All analysis methods and interpretations are the authors’ own.

For LPS serotype analysis, comparison of bioactivity among LPS serotypes was conducted using two-way ANOVA with Tukey’s *post hoc* test using GraphPad Prism (version 11).

## 3 Results

### 3.1 LPS from *E. coli* O26:B6 has the highest immunogenicity

We first compared the bioactivity of LPS from three *E. coli* serotypes. The three LPS serotypes differed markedly in their ability to activate NF-κB signalling in THP-1 cells. LPS from *E. coli* O26:B6 (B6 LPS) induced a strong response from the lowest concentration tested (1 ng/ml), which increased further and plateaued between 10 – 100 ng/ml, whereas LPS from *E. coli* O55:B5 (B5 LPS) and O127:B8 (B8 LPS) induced only a moderate response, and both remained significantly lower across the entire concentration range compared to B6 LPS (P < 0.001) (Supplementary Figure 3). Based on this result, the B6 LPS was selected for the *in vivo* study.

### 3.2 LPS induces sex-divergent immune responses

Following LPS infusion, rats from all LPS dose groups developed measurable changes in circulating leukocyte populations (Figure 2a,b). In females, the early effect of LPS was observed in the CD43lo/His48hi classical monocyte population (Figure 2a). Four days after infusion began, all three LPS doses strongly increased the percentage of classical monocytes in the total leukocyte population compared with controls. The largest effect was seen in Low group (mean difference: 8.29%, 95%CI: 4.01 – 12.58%, *P* = 0.006, d: 4.39), followed by the Mid group (mean difference: 8.93%, 95%CI: 3.22 – 14.64%, *P* = 0.012, d: 3.54) and the High group (mean difference: 5.66%, 95%CI: 1.19 – 10.13%, *P* = 0.025, d: 2.87). By day 18, LPS-induced monocyte responses had largely subsided, even though the subcutaneous LPS infusion was still ongoing. After the LPS infusion phase, the classical monocyte population rose again in the Low LPS group at day 46 (2.58%, 95% CI: 1.20 – 3.96%, *P* = 0.007, d: 4.23) compared to controls, and this effect lasted until day 74 (1.71%, 95% CI: 0.95– 2.48%, *P* = 0.003, d: 5.07). This late increase of classical monocytes was also observed in the Mid group, but only at the study endpoint (Figure 2b). Data for the female High group at days 46, 60 and 74 were unavailable due to premature euthanasia. No consistent effect of LPS on T cells, NK cells or B cells was detected in females at any dose level (Figure 2a,b, Supplementary Figure 4a).

In males, all three LPS doses likewise induced an early increase in the CD43Lo/His48hi classical monocyte population, but the response was more variable than in females (Figure 2c). After the initial increase, the circulating classical monocyte population in LPS-treated male rats dropped to a level similar to control males at day 32 and remained at the control level throughout the observation period (Figure 2d). The promoting effect of mid- and high-dose LPS on CD43Hi/His48Int-Lo non-classical monocyte populations lasted into the post-infusion phase and reached a significantly higher level than controls at day 60 (Mid: 1.09 %, 95 % CI 0.34–1.83 %, *P* = 0.016, d: 3.30; High: 2.16 %, 95 % CI 0.27–4.05 %, *P* = 0.034, d: 2.60) (Figure 2c, Supplementary Figure 4b).

The most prominent male-specific effect was a reduction in T cells during the infusion phase (Figure 2c). At day 4, the CD8^+^ cytotoxic T cell population was reduced in all LPS groups compared to control males (Low: −5.00 %, 95 % CI −7.90 to −2.20 %, *P* = 0.200, r_rb: −1.00; Mid: −5.03 %, 95 % CI −8.29 to −1.77 %, *P* = 0.013, d: −3.50; High: −6.03 %, 95 % CI −11.36 to −0.70 %, *P* = 0.035, d: −2.57) (Figure 2d). The T cell populations gradually recovered toward control level after LPS infusion ceased, except for CD8^+^ T cells in the High group, which remained lower than controls untill the end of the study (day 76: −1.67 %, 95 % CI −3.31 to −0.02 %, *P* = 0.048, d: −2.30) (Figure 2c,d).

### 3.3 LPS-induced changes are transient regardless of the dose

No significant differences in circulating immune cell populations were detected between LPS doses in either sex (Supplementary Figure 4). Therefore, the three LPS dose groups were pooled, and the differences between pooled LPS groups and the sex-matched controls were evaluated over the entire study period (Figure 3). The LOWESS analysis confirmed the shared early immune responses in both sexes. The classical monocyte population was significantly increased in LPS-treated animals during the first 2 – 3 weeks of infusion (female: day 4 to day 15; males: day 8 to day 18), then gradually decreased despite that LPS infusion was still ongoing (Figure 3). In males, LPS also promoted the non-classical (CD43Hi/His48Int-Lo) monocyte population throughout the infusion and post-infusion phases, and this shift was not detected in females.

**Figure 3.**
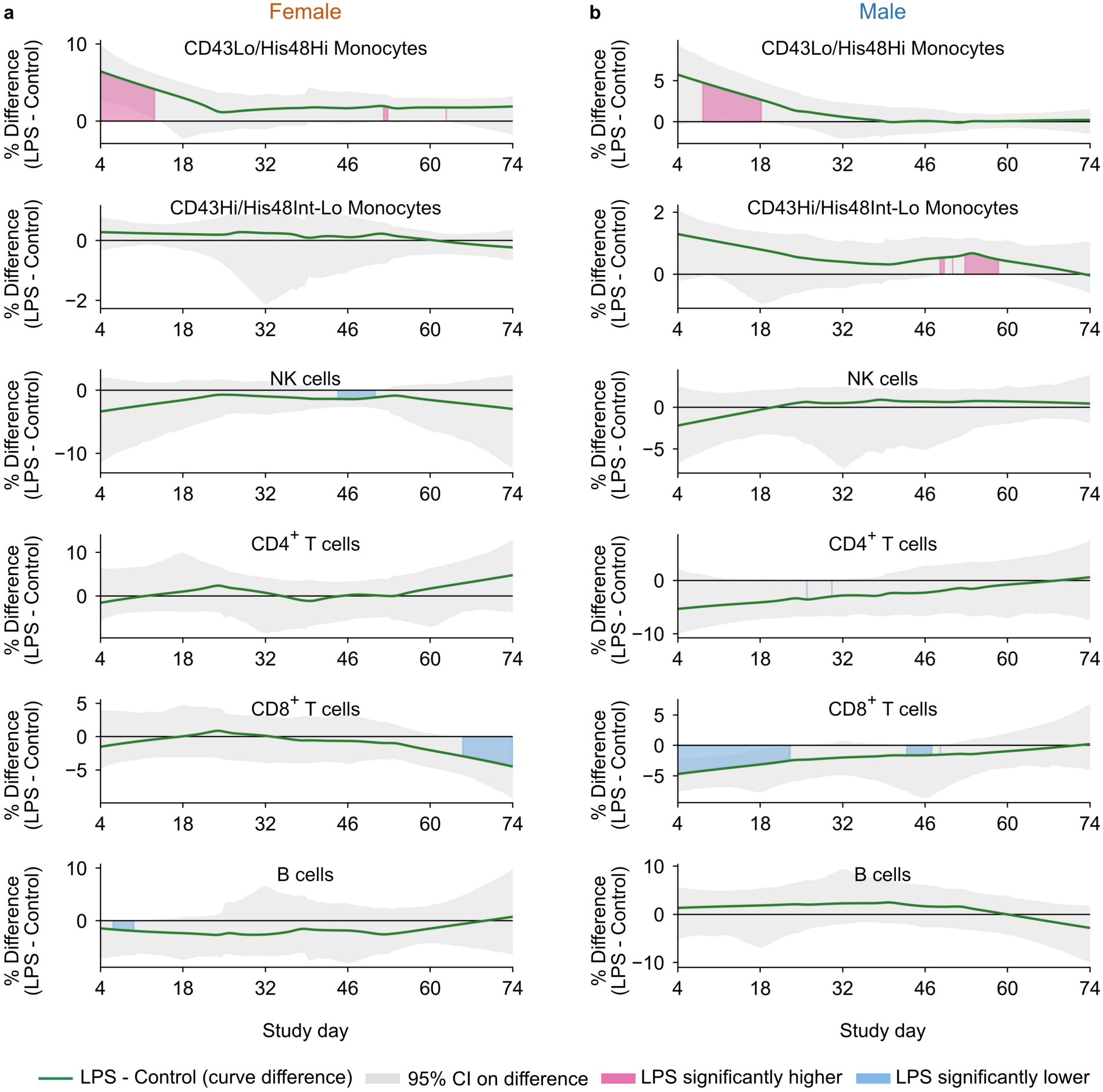
Dynamic changes in circulating leukocyte populations in response to LPS. LOWESS-smoothed trajectories of leukocyte populations in the three LPS groups combined versus control in females (a) and males (b). Data shown as the difference between curves (LPS − control; green line, % of leukocytes) with its approximate 95 % confidence interval (CI, grey band). Shaded regions mark intervals in which the 95% CI of the difference between LPS and Control groups did not cross 0 (pink, LPS significantly higher; blue, LPS significantly lower). Control: n = 3 per sex; LPS pooled: n = 8 males, n = 9 females on day 4 and 18, n = 8 females on day 32 and n = 6 females on day 46, 60 and 74.

The pooled analysis also revealed sex-divergent T cell kinetics. In males, CD8⁺ T cells were significantly reduced from day 4 (−5.30%, *P* = 0.018) until approximately day 24 and gradually returned to control levels after LPS infusion ceased. In females, by contrast, CD8⁺ T cell populations did not differ from controls during the infusion phase; instead, after LPS infusion ceased, this population decreased from approximately day 65 to the study endpoint (−6.18 % at day 74, *P* = 0.037). NK cells were significantly reduced in females during the infusion phase (approximately days 5–20; −5.47 % at day 4, *P* = 0.024) but were unaffected in males. B cell trajectories did not differ from controls in either sex.

### 3.4 LPS infusion shifted splenic lymphocyte composition

At the study endpoint, spleens from LPS-treated animals were compared with controls to determine whether the changes observed in circulation were reflected in a secondary lymphoid organ (Figure 4). As the female High LPS animals had been excluded at endpoint, the female LPS groups comprised the Low and Mid groups (n = 6).

**Figure 4.**
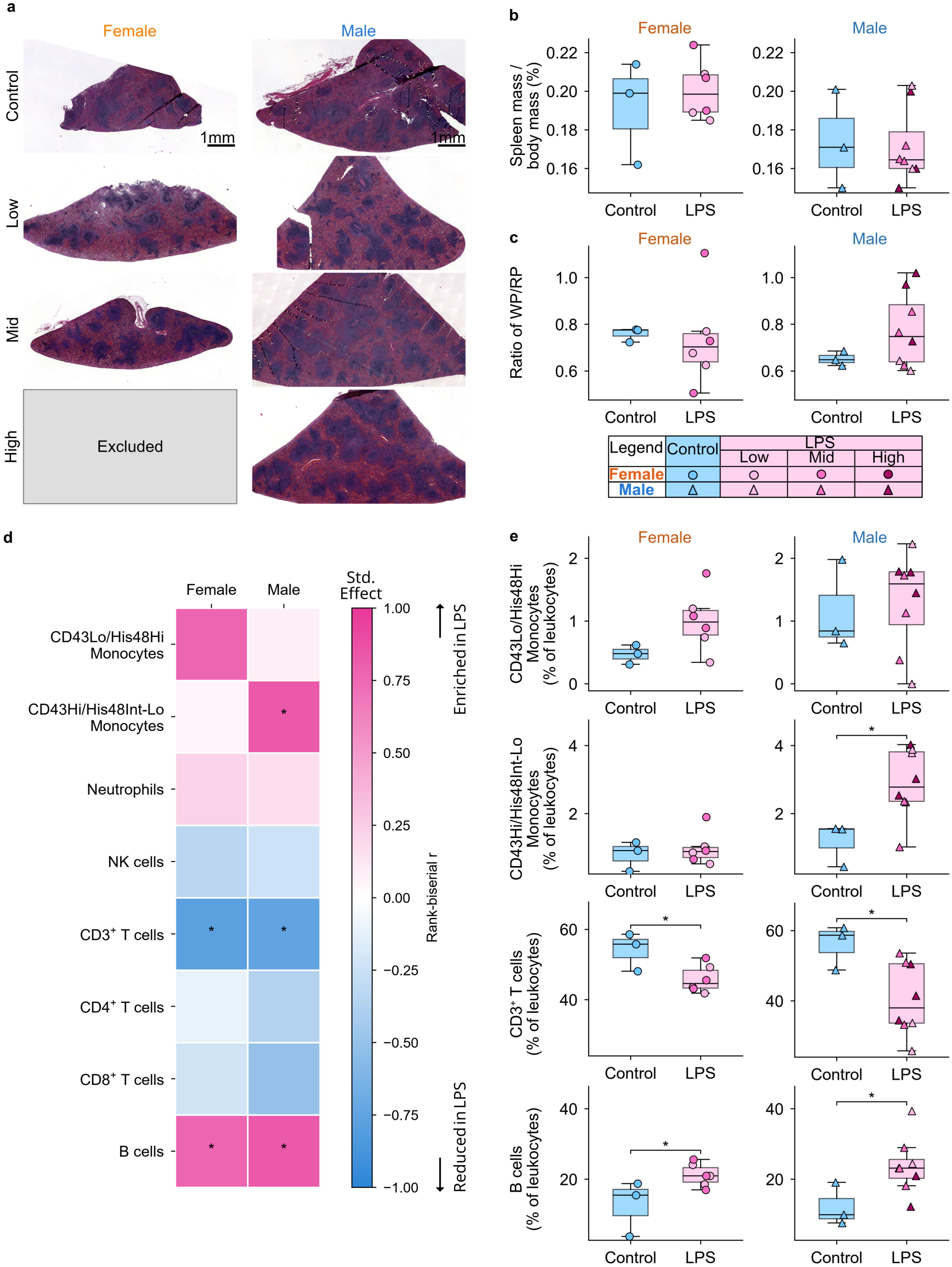
Spleen morphology and splenic immune cell composition at the study endpoint. (a) Representative haematoxylin and eosin-stained whole-spleen cross-sections from each group. The female High group was excluded from the endpoint analysis. Scale bar, 1 mm. (b) Percentage of spleen mass relative to body mass. (c) Ratio of white pulp to red pulp area, quantified on whole-section images. (d) Standardised effect of pooled LPS relative to control for each splenic leukocyte population (rank-biserial correlation; range −1 to 1). (e) Frequencies of classical monocytes (CD43Lo/His48Hi), non-classical monocytes (CD43Hi/His48Int-Lo), CD3⁺ T cells and B cells among splenic leukocytes. Box plots show the median and interquartile range; whiskers extend to the most extreme values within 1.5 × the interquartile range, and symbols represent individual animals (circles, female; triangles, male). Symbol fill indicates different dose groups. Control: n = 3 per sex; LPS pooled: n = 6 females and 8 males. Pooled LPS was compared with control by Student’s or Welch’s t-test or Mann-Whitney U test; \**P* < 0.05.

Splenic immune cell composition showed shifts consistent with those in blood (Figure 4d,e). Classical monocyte populations were expanded in both sexes. The male-specific increase of CD43Hi/His48Int-Lo non-classical monocyte population was also present in the spleen at endpoint (HL: 1.92 %, 95 % CI 0.80–2.59 %, *P* = 0.048, r_rb: 0.83). Compared with sex-matched controls, LPS-treated rats showed marginal reduction in CD4⁺ and CD8⁺ T cell subsets, amounting to a significant reduction in total T cells (CD3⁺) in both sexes (females: −8.25 %, 95 % CI −15.60 to −0.90 %, P = 0.033, d: −1.74; males: −15.61 %, 95 % CI −30.16 to −1.07 %, *P* = 0.038, d: −1.83). Additionally, the LPS infusion provoked B cell population in both sexes (females: 8.52 %, 95 % CI 0.12–16.92 %, *P* = 0.048, d: 1.41; males: 11.63 %, 95 % CI 0.03–23.23 %, *P* = 0.050, d: 1.64).

Despite changes in splenic immune cell populations, the physical structure of the spleen was minimally affected by LPS (Figure 4a). Percentage of spleen mass to total body mass did not differ between LPS and Control (females: 0.009 %, 95 % CI −0.023 to 0.041 %, P = 0.529; males: −0.002 %, 95 % CI −0.034 to 0.030 %, P = 0.877; Figure 4b), and the ratio of white to red pulp area was similar between groups (females: −0.02, 95 % CI −0.31 to 0.27, P = 0.853; males: 0.12, 95 % CI −0.09 to 0.34, P = 0.227; Figure 4c). No dose-dependent trend was evident in either measure.

### 3.5 LPS was present in synovial fluid and synovium but did not induce synovitis or cartilage degeneration

To determine whether circulating LPS reached the joint, we examined LPS in the synovial membrane and synovial fluid (Figure 5a,b). IF staining showed that E. coli LPS lipid A was present in the synovial membrane of all groups and both sexes, mainly localised along the synovial lining layer. Consistently, LPS was detected in synovial fluid lavage from all animals, including controls (0.01–0.16 EU/ml). The LPS concentration of LPS-treated animals was slightly higher than in sex-matched controls, but the difference was not statistically significant (females: 0.035 EU/ml, 95 % CI −0.060 to 0.129 EU/ml, *P* = 0.414; males: 0.026 EU/ml, 95 % CI −0.037 to 0.089 EU/ml, *P* = 0.378; Figure 5a,b).

**Figure 5.**
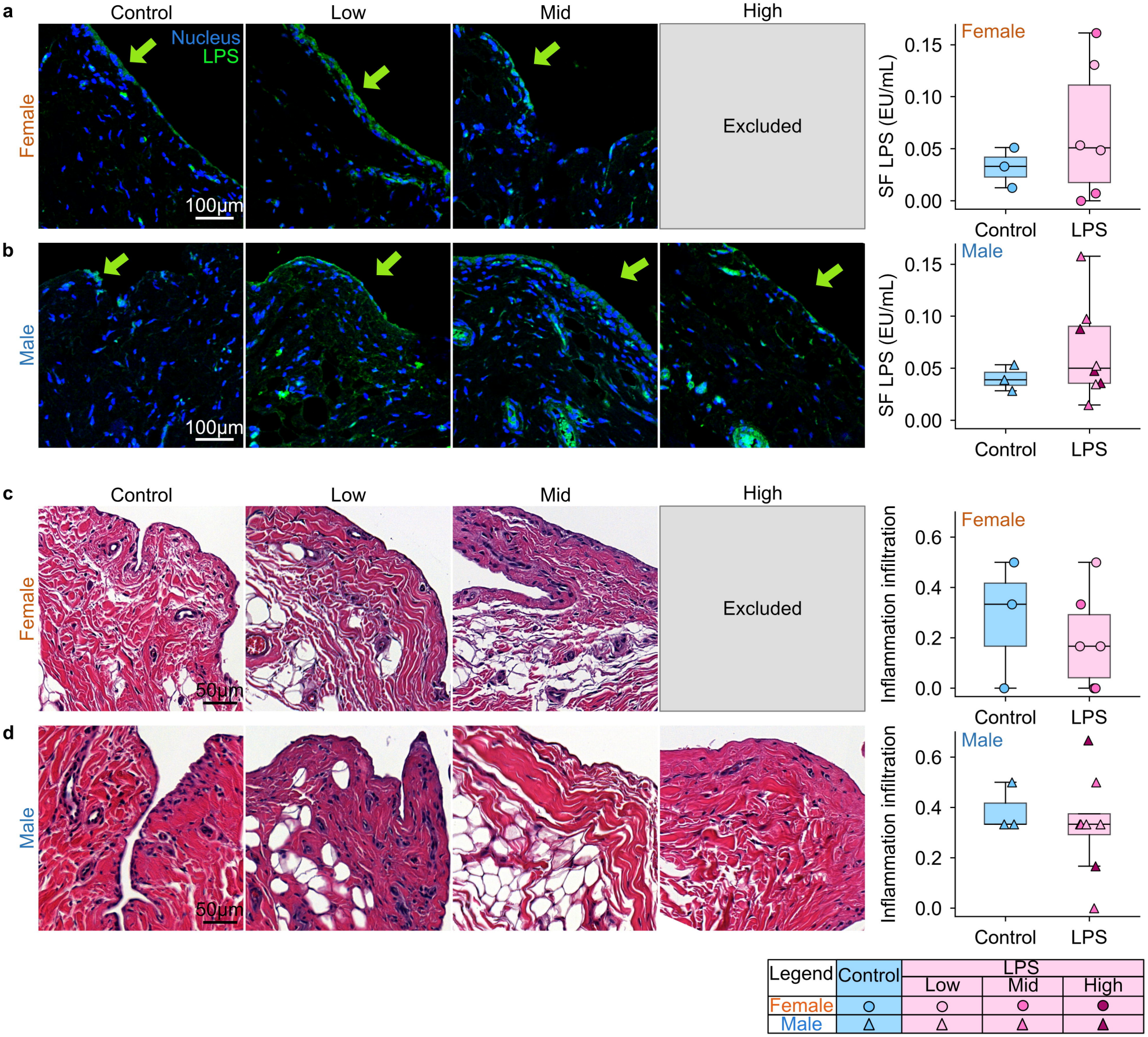
LPS in synovial fluid and synovial membrane. Representative immunofluorescence images showing the distribution of LPS in the synovial membrane, and the concentration of LPS measured in synovial fluid (SF) lavage in (a) females and (b) males. The green arrows indicate LPS along the synovial lining. Scale bar: 100 µm. Representative images of haematoxylin and eosin (H&E)-stained synovial membrane sections and immune infiltration scores in female (c) and male (d) animals. Scale bar, 50 µm. The female High group was excluded from endpoint analysis. Box plots show the median and interquartile range; whiskers extend to the most extreme values within 1.5 × the interquartile range; symbols are individual animals (circles, female; triangles, male), with fill indicating dose group. Control: n = 3 per sex; LPS pooled: n = 6 females (Low and Mid) and 8 males. The LPS group was compared with control using Student’s t-test (synovial fluid LPS, both sexes; infiltration score, females) or Mann-Whitney U test (infiltration score, males).

Despite LPS in the synovium and synovial fluid lavage, immune cell infiltration in synovium, as assessed by Krenn’s inflammation infiltration score, did not differ between the LPS and control groups in females (mean difference: −0.08, 95 % CI −0.44 to 0.27, *P* = 0.598, d: −0.37) and males (HL: 0.00, 95 % CI −0.17 to 0.08, *P* = 0.655, r_rb: −0.21) (Figure 5c,d). Total Krenn’s synovitis score was low in all animals (Supplementary Figure 5a). All three control females and four of six LPS-treated females fell within the range corresponding to absent synovitis (grade 0–1), and two of six LPS-treated females (both from the Low group) showed low-grade synovitis (grade 2–4). In males, synovitis was absent in two of three controls and five of eight LPS-treated animals, whereas one control and three of eight LPS-treated animals (all three from the High group) had low-grade synovitis (Supplementary Table 2).

Nevertheless, cartilage in LPS groups showed minimal matrix loss, as suggested by toluidine blue staining (Figure 6a,b). The average cartilage degeneration score (CDS) from tibial plateaus and femoral condyles was low in all groups, ranging from 0 – 2 on a scale with a maximum of 15, and did not differ between LPS-treated and control rats in either sex (females: Low: HL 0.04, 95 % CI −0.29 to 0.42, *P* = 1.000; Mid: HL 0.13, 95 % CI −0.21 to 0.25, *P* = 1.000; males: Low: HL −0.15, 95 % CI −0.29 to 0.00, *P* = 0.400; Mid: 0.15, 95 % CI −0.39 to 0.69, *P* = 0.476; High: 0.44, 95 % CI −0.05 to 0.94, *P* = 0.068). The medial tibial plateau, the region most susceptible to degeneration, was also unaffected by LPS infusion (Figure 6c,d).

**Figure 6.**
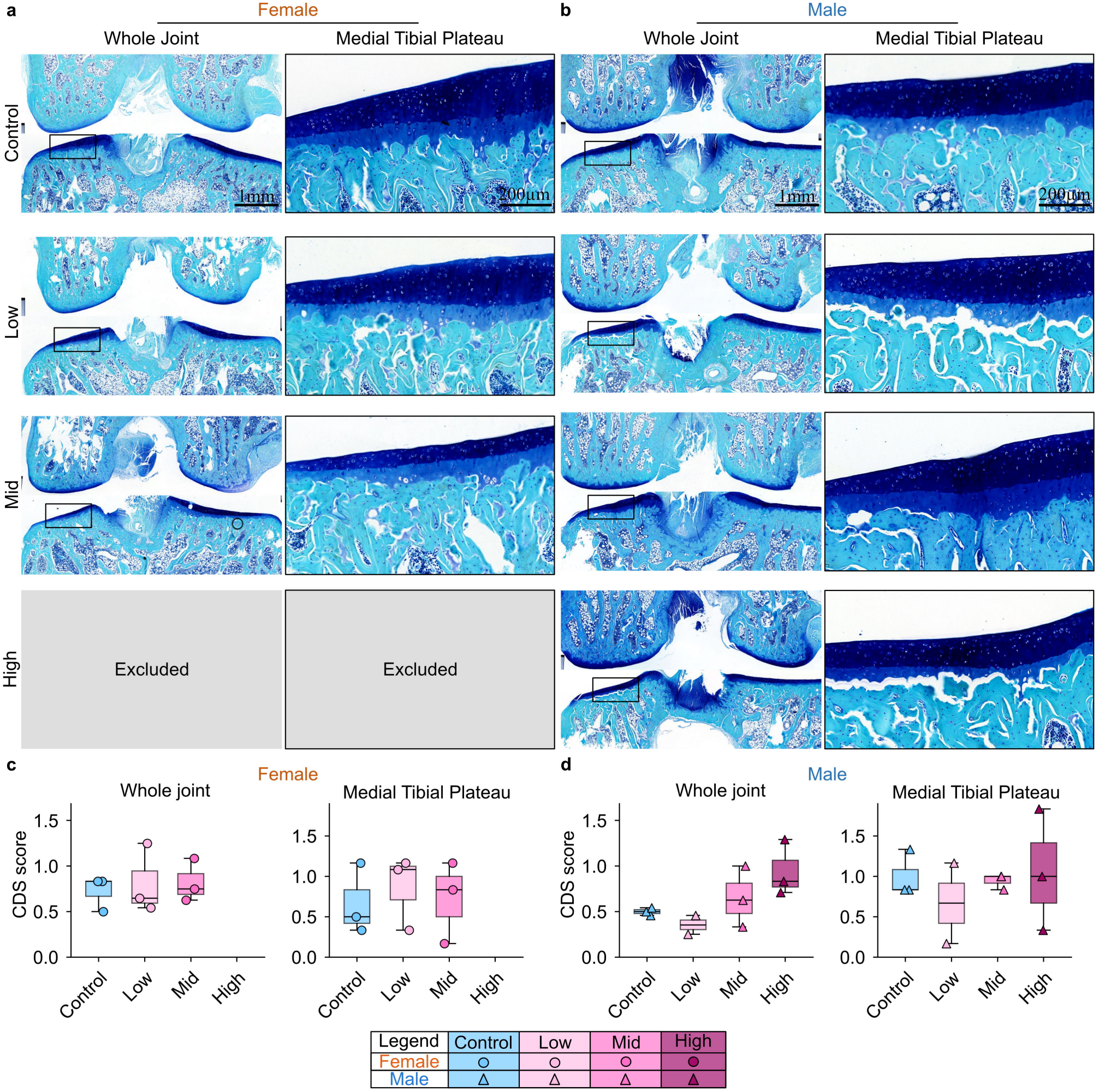
Cartilage degeneration assessment. Representative toluidine blue staining showing the whole knee joint (scale bar: 1mm) and the medial tibial plateau (MTP) (scale bar: 200 µm) from female (a) and male (b) in each group. Black boxes indicate the area where high-magnification images of the MTP were taken. Cartilage degeneration score (CDS) averaged across four scored regions (lateral and medial tibial plateaus, and lateral and medial femoral condyles) and for the MTP regions in female (c) and male (d). The female High group was excluded from the endpoint analysis. Box plots show the median and interquartile range; whiskers extend to the most extreme values within 1.5 × the interquartile range; symbols are individual animals (circles, female; triangles, male), with fill indicating dose group. Control, n = 3 per sex; Low, n = 3 females and 2 males; Mid, n = 3 per sex; High, n = 3 males. We compared each dose with the control using Student’s t-test or Mann-Whitney U test, depending on the data distribution.

### 3.6 Sex differences in animals’ tolerance to LPS infusion

Having established that chronic LPS exposure contributed to systemic and splenic immune changes but not knee joint damage, we next examined how animals tolerated LPS infusion. First, LPS released from the pumps remained bioactive in vitro, retaining over 75% of the immunogenic activity of freshly prepared LPS for the first 32 days. Afterwards, the bioactivity declined, likely due to prolonged incubation at 37°C, since free LPS also declined in parallel. Notably, it remained significantly above the no-LPS control up to day 74 (Supplementary Figure 6). *In vivo*, Plasma LPS was detectable in all animals throughout the study. In females, LPS infusion elevated plasma LPS concentration above sex-matched control, reaching significance in the Low group at day 60 (mean difference, 0.89 EU/ml, 95% CI: 0.28-1.50 EU/ml, *P* = 0.015, d = 3.33) (Figure 7a), and the pooled LPS group was significantly higher than controls during and after the infusion phase (Figure 7b). In males, plasma LPS concentration was similar between LPS-treated and the control rats at any dose or time point (Figure 7a,b), although males and females received identical weight-adjusted doses. This sex-divergent pattern may reflect differences in the capacities of male and female plasma to neutralise or mask LPS. When E. coli B6 LPS was spiked into plasma from healthy female and male rats *in vitro*, only 4.10% (95% CI: 3.21– 4.99%) of the added LPS was detectable in female plasma, marginally higher than 2.96% (95% CI: 1.30–4.61%) in male plasma (*P* = 0.058), suggesting that males could tolerate relatively more LPS than females (Figure 7c).

**Figure 7.**
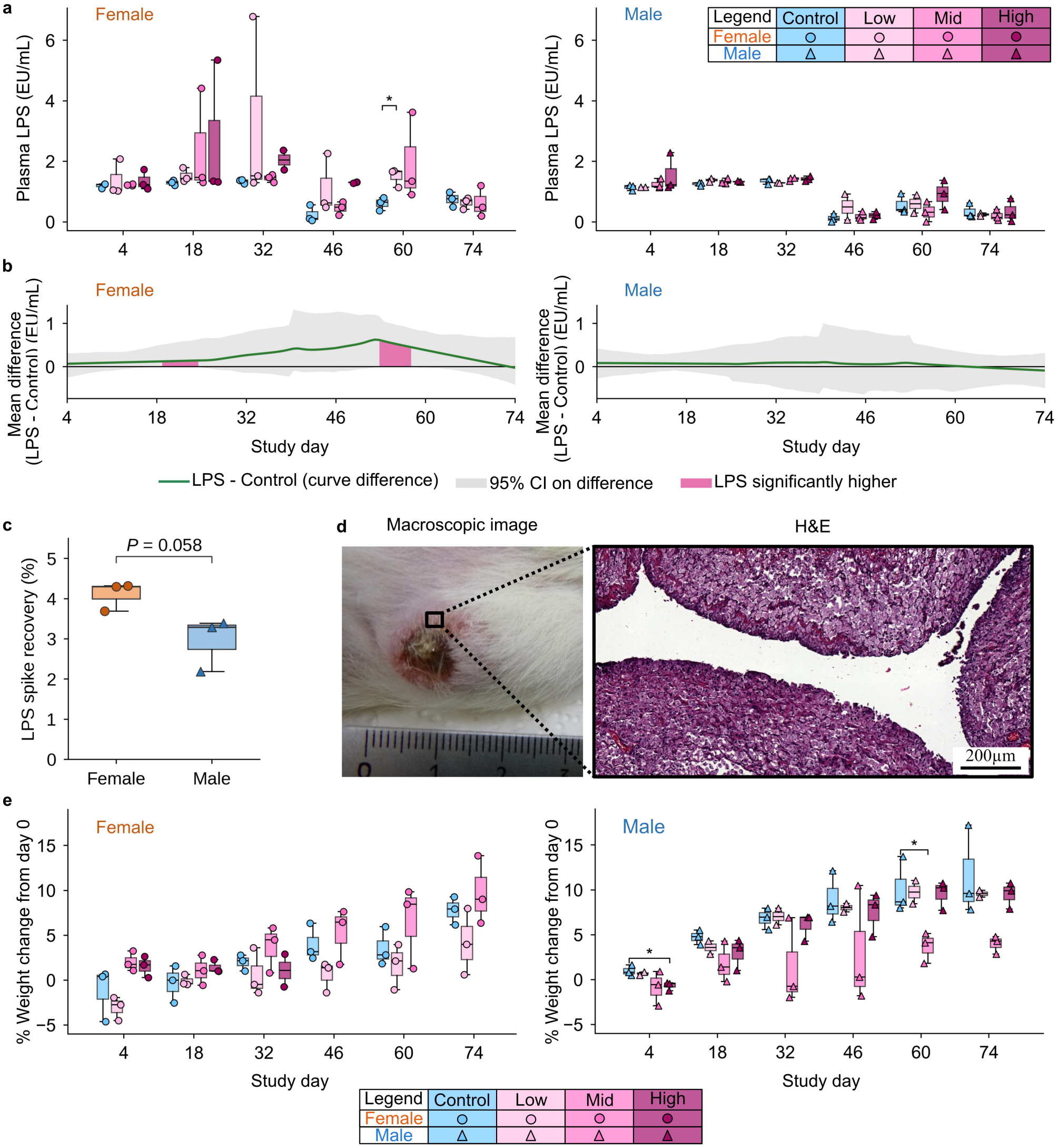
Sex differences in circulating LPS concentration, LPS recovery rate in plasma and animals’ tolerance to LPS infusion. (a) Plasma LPS concentration over time in females and males. Each LPS dose was compared with control at each timepoint by Student’s or Welch’s t-test or Mann-Whitney U test according to the distribution of the data; \**P* < 0.05. (b) LOWESS-smoothed trajectories of the pooled LPS groups versus control, shown as the mean difference between LPS and Control groups (green line) with its approximate 95 % confidence interval (grey band). Pink shading marks intervals in which the confidence interval excludes zero. (c) Spike recovery rate of LPS in healthy rat plasma, measured by LAL assay. N = 3 plasma donors per sex; Student’s t-test was used to compare males and females. (d) Macroscopic image of skin ulceration at the pump implantation site in a High-group female (ruler in cm) and haematoxylin and eosin (H&E)-stained section of the ulcer margin showing infiltration by foamy histiocytes (scale bar, 200 µm). (e) Body weight change from day 0 (before surgery) in females and males. Each LPS dose was compared with control at each timepoint by Student’s or Welch’s t-test or Mann-Whitney U test according to the distribution of the data; \**P* < 0.05. Box plots show the median and interquartile range; whiskers extend to the most extreme values within 1.5 × the interquartile range; symbols are individual animals (circles, female; triangles, male), with fill indicating dose group. Group sizes per timepoint: Control, n = 3 per sex; Low, n = 3 females and 2 males; Mid, n = 3 per sex; High, n = 3 males and n = 3 females at day 4 and 18, 2 females at day 32 and 0 female at day 46, 60 and 74.

All High group females developed skin ulceration at the pump implantation site during and after the LPS infusion period (day 27 – 40) (Figure 7d). Histological evaluation of the ulcer margin showed disruption of the normal skin structure by a dense infiltrate of foamy histiocytes, indicating chronic inflammation (Figure 7d). No male at any dose and no female at Low or Mid dose developed ulceration. Because of skin ulceration, all three females from the High group were euthanised prematurely. Apart from this adverse event, no LPS dose induced weight loss relative to the day-0 baseline during the observation period, although the Mid group gained less weight than male controls (day 60, *P* = 0.035) (Figure 7e).

## 4 Discussion

This study characterised systemic and joint responses to sustained LPS exposure in male and female adult rats. Continuous LPS infusion induced transient changes in circulating immune cell populations, with distinct temporal patterns between sexes, and altered splenic immune composition at the study endpoint. However, LPS exposure did not increase synovial inflammation or cartilage degeneration. Together, these findings indicate that sustained systemic LPS exposure can alter systemic immunity but is insufficient to initiate knee joint pathology in otherwise healthy adult rats.

The most consistent early response to LPS was an increase in circulating classical monocytes in both sexes. This response subsided within 2–3 weeks despite continued LPS infusion, suggesting adaptation to sustained endotoxin exposure (Figure 2, 3). Prolonged or repeated LPS exposure is known to attenuate subsequent innate immune responses, commonly described as endotoxin tolerance ^50^. Specifically, monocytes of sepsis survivors and cystic fibrosis patients were shown to be more immunotolerant with lower NF-κB expression and antigen presentation ^51,52^. Although this mechanism was not directly assessed here, it could contribute to the transient nature of the circulating monocyte response. Moreover, increasing the LPS dose did not induce progressively greater changes of immune populations, indicating that the systemic immune response was not directly proportional to the administered dose (Figure 2 and Supplementary Figure 4).

Immune cell proportion kinetics in response to LPS exposure differed between males and females. Specifically, CD8⁺ T cells decreased in both sexes but with different timing. In males, the decline occurred during and shortly after LPS infusion, whereas in females the reduction appeared only towards the end of the observation period (Figure 2, 3). Additionally, only males exhibited a prolonged increase in non-classical monocytes and only females showed a transient reduction in NK cells (Figure 3). Despite these differences in circulating immune cell kinetics, endpoint splenic responses with reduced T-cell and increased B-cell populations were consistently observed in both sexes (Figure 4). Sex differences in the responding immune cell populations and their timing were evident even with this small group size. These findings support the continued inclusion of both sexes when investigating sustained endotoxin exposure.

Despite the observed systemic immune response, LPS exposure did not induce detectable joint injury. LPS was present in synovial fluid and synovium (Figure 5), yet synovitis score and cartilage degeneration score were not increased at any dose of LPS infusion compared to control animals (Figure 5, 6). This was unexpected, as increased LPS presence in the synovial fluid and plasma has been associated with OA severity and synovial macrophage infiltration ^17^, and a single i.p. injection of high dose LPS (1mg/kg of body mass) was reported to exacerbate post-traumatic OA in mice ^35^.

One possible explanation for the absence of knee damage may be a protective mechanism of the joint itself. We previously reported that LPS concentration in the joint synovial fluid wasn’t significantly different between OA and non-OA joints and identified fibronectin, which binds LPS and limits its activity, as a candidate protective factor within the joint ^42^. Local binding or neutralisation of LPS ^53^ may therefore contribute to maintaining joint homeostasis despite systemic LPS exposure. In addition, in this study we observed that circulating monocyte levels returned to control levels during the active LPS infusion phase (Figure 3), so the joint was exposed to a sustained endotoxin load but not to a sustained innate immune-mediated inflammatory response, which may further explain the absence of a local effect. Together, our results suggest that systemic LPS exposure alone is insufficient to initiate joint degeneration.

This study was exploratory in nature and included small group sizes, which limits statistical power. Furthermore, all females receiving the highest LPS dose developed local skin ulcers and had to be excluded from endpoint analyses, which further reduced the female sample size. Finally, the animals were healthy at the start of the study. These findings addressed the capacity of LPS to initiate joint pathology in healthy joints but do not exclude its capacity to exacerbate OA in injured joints or metabolically compromised individuals.

In conclusion, sustained systemic LPS exposure induced sex-dependent changes in circulating immune cells, with self-limited innate immune activation and prolonged lymphocyte perturbations, but did not induce synovitis or cartilage degeneration in healthy adult rats. Our results do not support systemic LPS as an independent trigger of knee OA and instead suggest that its effects on the joint may be context dependent. Future studies combining sustained LPS exposure with metabolic or mechanical risk factors may define the conditions under which systemic endotoxemia contributes to knee OA.

## Data availability

The data that support the findings of this study are openly available in the ETH Zurich Research Collection under the DOI https://doi.org/10.3929/ethz-c-000810331.

Supplementary information accompanies the paper on the *Experimental & Molecular Medicine* website (http://www.nature.com/emm/).

## Acknowledgements

The authors thank the ScopeM facility and the flow cytometry facility at ETH Zurich for providing technical support.

## Contributions

K.B. and S.Z. contributed to conception, design, data acquisition, analysis, and interpretation, drafted and critically revised the manuscript; M.F. contributed to data acquisition, analysis, and critically revised the manuscript; D.F. contributed to data acquisition, and critically revised the manuscript. G.B. and M.Z.W. contributed to funding acquisition, conception, design, and critically revised the manuscript; All authors gave final approval and agreed to be accountable for all aspects of the work.

## Ethics declarations

### Consent for publication

All authors have consented to the publication of this manuscript <u>Ethics approval</u>

The animal study was approved by the Veterinary Office of the Canton Zürich (License No. ZH158/2021) and conducted at ETH Phenomics Center, ETH Zurich.

