## Supplementary tables and figures for "Sustained Systemic LPS Exposure Induces Sex-Divergent Immune Responses but Not Knee Joint Degeneration"

Correspondence: Shipin Zhang, Email: [shipin.zhang@hest.ethz.ch](mailto:shipin.zhang@hest.ethz.ch)

This file includes:

Supplementary Tables 1 to 2

Supplementary Figures 1 to 6.

### Supplementary Tables

#### Supplementary Table 1. Antibody panel for immunophenotyping of rat peripheral blood mononuclear cells and splenocytes.

| **Target** | **Fluorochrome** | **Clone** | **Supplier, catalogue no.** | **Dilution** |
| --- | --- | --- | --- | --- |
| CD45 | Alexa Fluor 700 | OX-1 | BioLegend #202218 | 1:40 |
| Granulocyte marker | FITC | HIS48 | Invitrogen #11-0570-82 | 1:40 |
| CD43 | PE | W3/13 | BioLegend #202812 | 1:20 |
| CD3 | BV605 | 1F4 | BD Horizon #563949 | 1:40 |
| CD4 | V450 | OX-35 | BD Horizon #561579 | 1:100 |
| CD8a | PerCP-eFluor 710 | OX8 | Invitrogen #46-0084-82 | 1:80 |
| CD45R | PE-Cy7 | HIS24 | Invitrogen #25-0460-82 | 1:40 |
| CD161a | APC | 3.2.3 | BioLegend #205606 | 1:40 |

#### Supplementary Table 2. Krenn’s Synovitis grade by group and sex

|  |  |  | Krenn’s synovitis score | | |
| --- | --- | --- | --- | --- | --- |
|  |  |  | Sum 0-1 No synovitis  n (%) | Sum 2-4 Low-grade synovitis  n (%) | Sum 5-9 High-grade synovitis  n (%) |
| Control |  | Female  (n = 3) | 3 (100) | 0 (0) | 0 (0) |
|  |  | Male  (n = 3) | 2 (66.7) | 1 (33.3) | 0 (0) |
| LPS | Low | Female  (n = 3) | 1 (33.3) | 2 (66.7) | 0 (0) |
|  |  | Male  (n = 2) | 2 (100) | 0 (0) | 0 (0) |
|  | Mid | Female  (n = 3) | 3 (100) | 0 (0) | 0 (0) |
|  |  | Male  (n = 3) | 3 (100) | 0 (0) | 0 (0) |
|  | High | Female  (n = 0) | Excluded | Excluded | Excluded |
|  |  | Male  (n = 3) | 0 (0) | 3 (100) | 0 (0) |

### Supplementary figures

#### Supplementary Figure 1

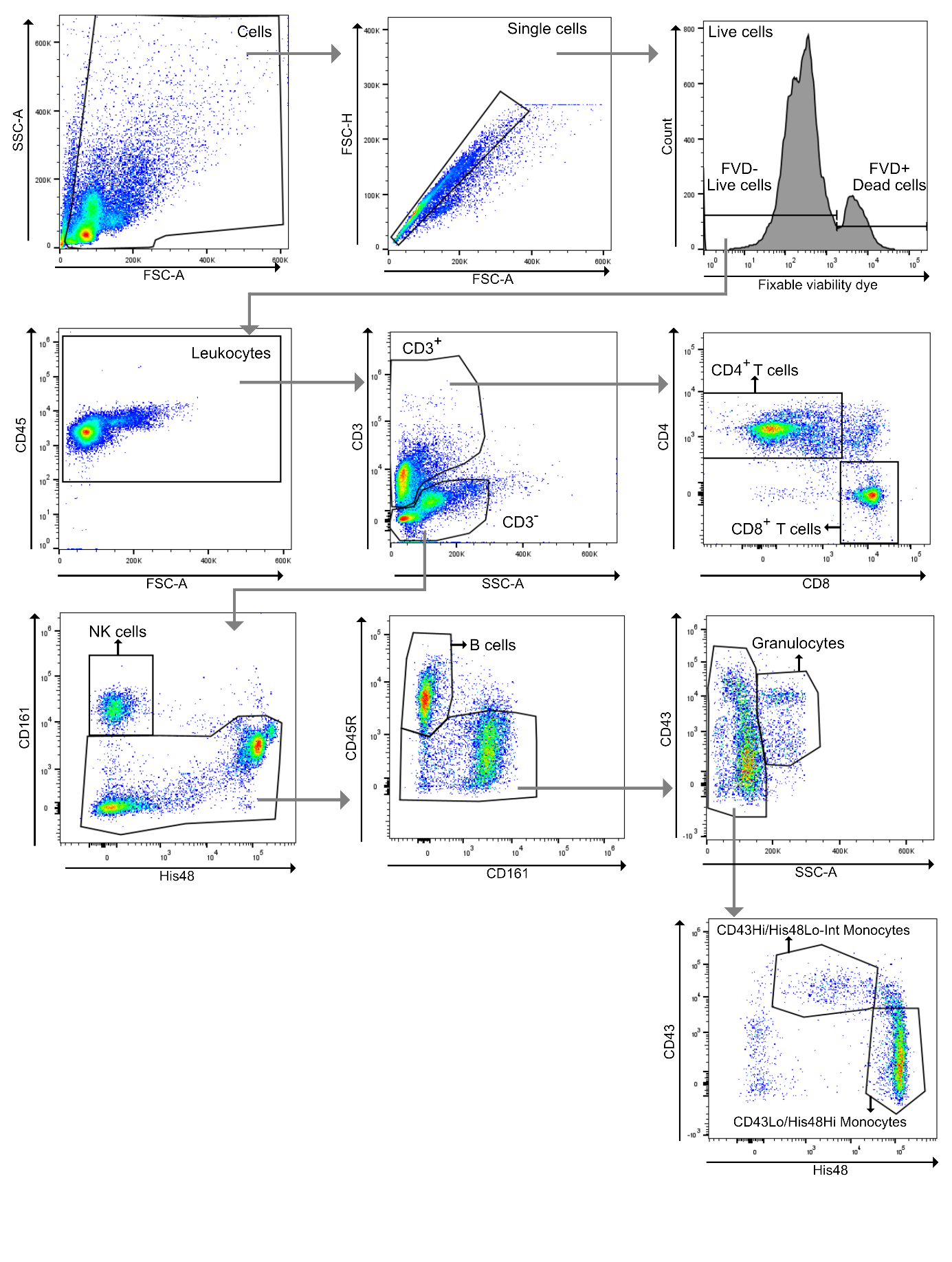

Supplementary Figure 1. Gating strategy for peripheral blood leukocytes.

#### Supplementary Figure 2

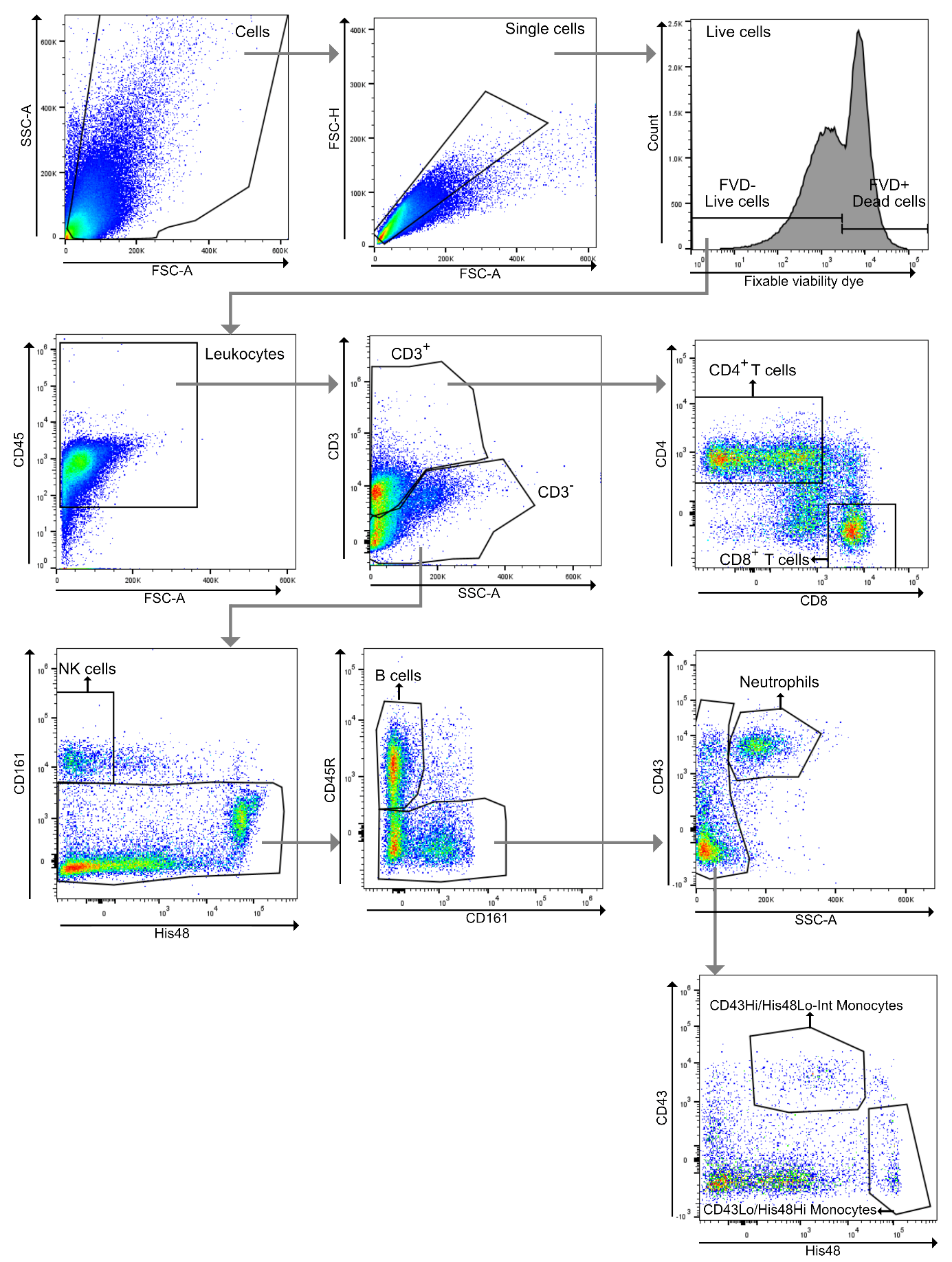

Supplementary Figure 2. Gating strategy for splenic immune cells.

#### Supplementary Figure 3

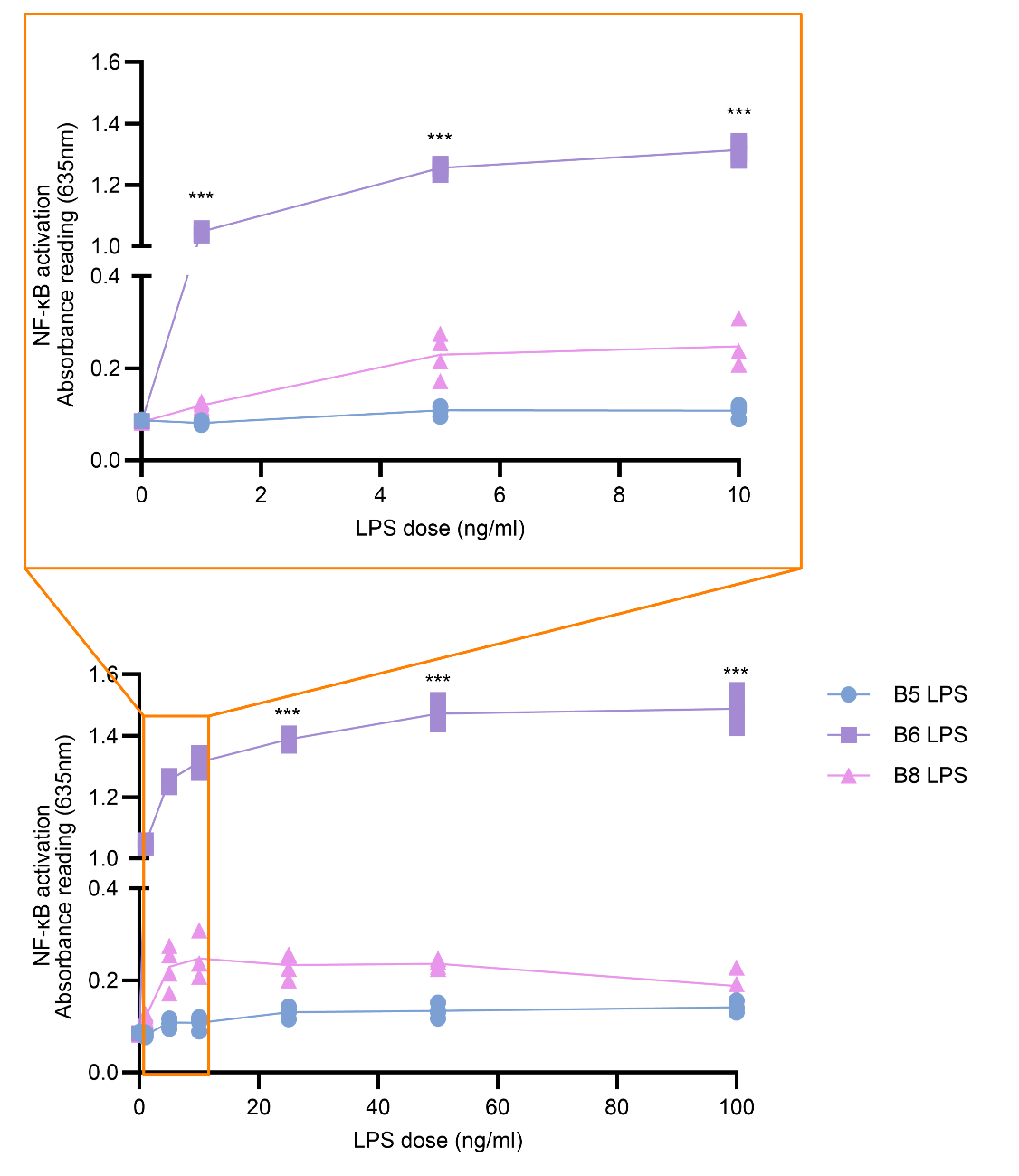

Supplementary Figure 3. Dose-dependent NF-κB activation from different serotypes of Lipopolysaccharide (LPS). B5 LPS: LPS from E. Coli O55:B5; B6 LPS: LPS from E. coli O26:B6; B8 LPS: LPS from E. Coli O127:B8. N = 3 samples per group per dose. Comparisons between groups at each dose were performed by One-way ANOVA. *** *P* < 0.001.

#### Supplementary Figure 4

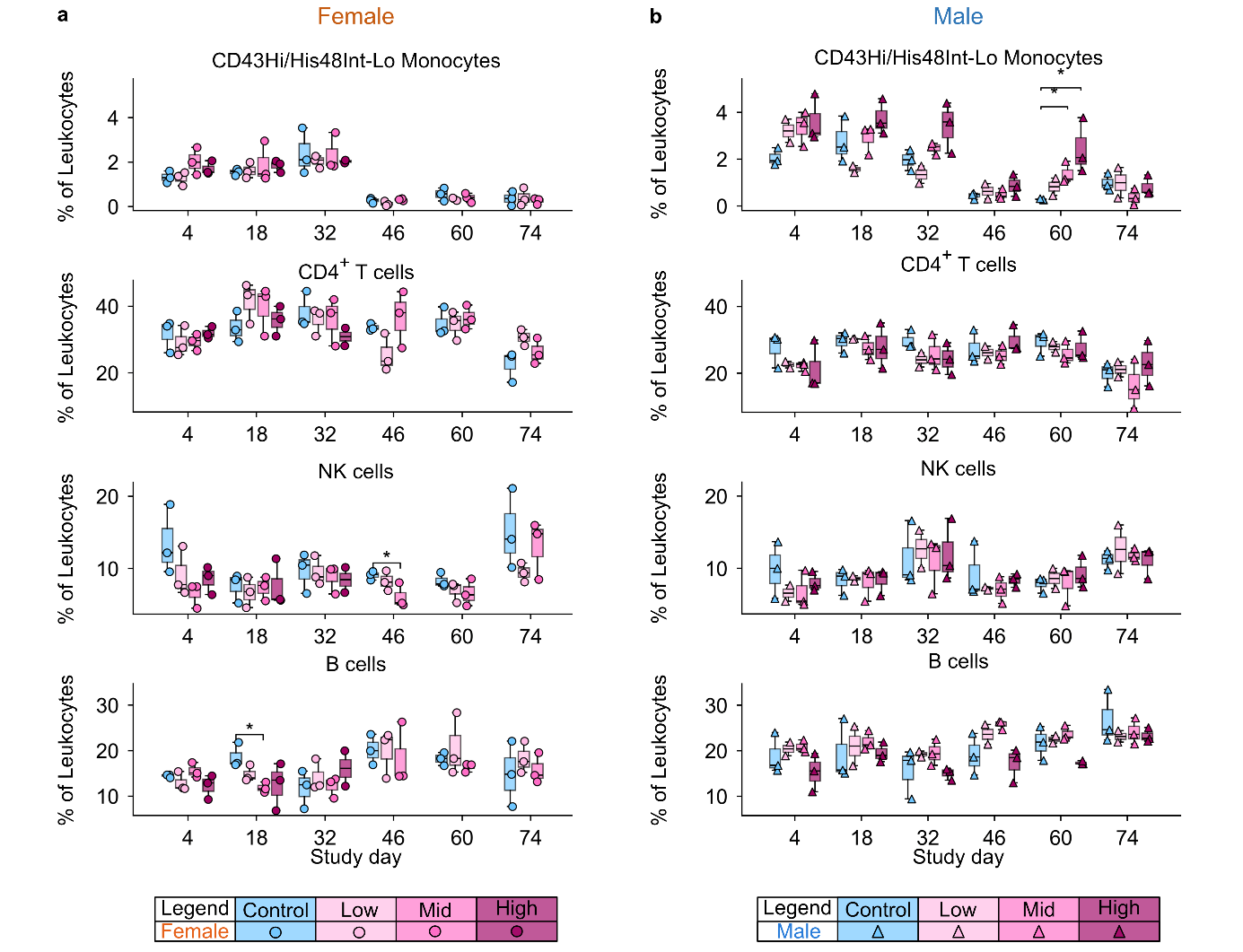

Supplementary Figure 4. Frequency of CD43Hi/His48Int-Lo non-classical monocytes, CD4^+^ T cells, Natural Killer (NK) cells and B cells among total circulating leukocytes over time in (a) females and (b) males. Box plots show median and interquartile range, whiskers extend to the most extreme values within 1.5 × the interquartile range, and symbols represent individual animals (circles, female; triangles, male). Control, n = 3 per sex; Low, n = 3 females and 2 males; Mid, n = 3 per sex; High, n = 3 per males, n = 3 on day 4 and 18, n = 2 on day 32, and n = 0 on day 46, 60 and 74 for females. Each dose was compared with the sex-matched control by Student's or Welch's t-test or Mann-Whitney U test according to the distribution of the data; **P* < 0.05

#### Supplementary Figure 5

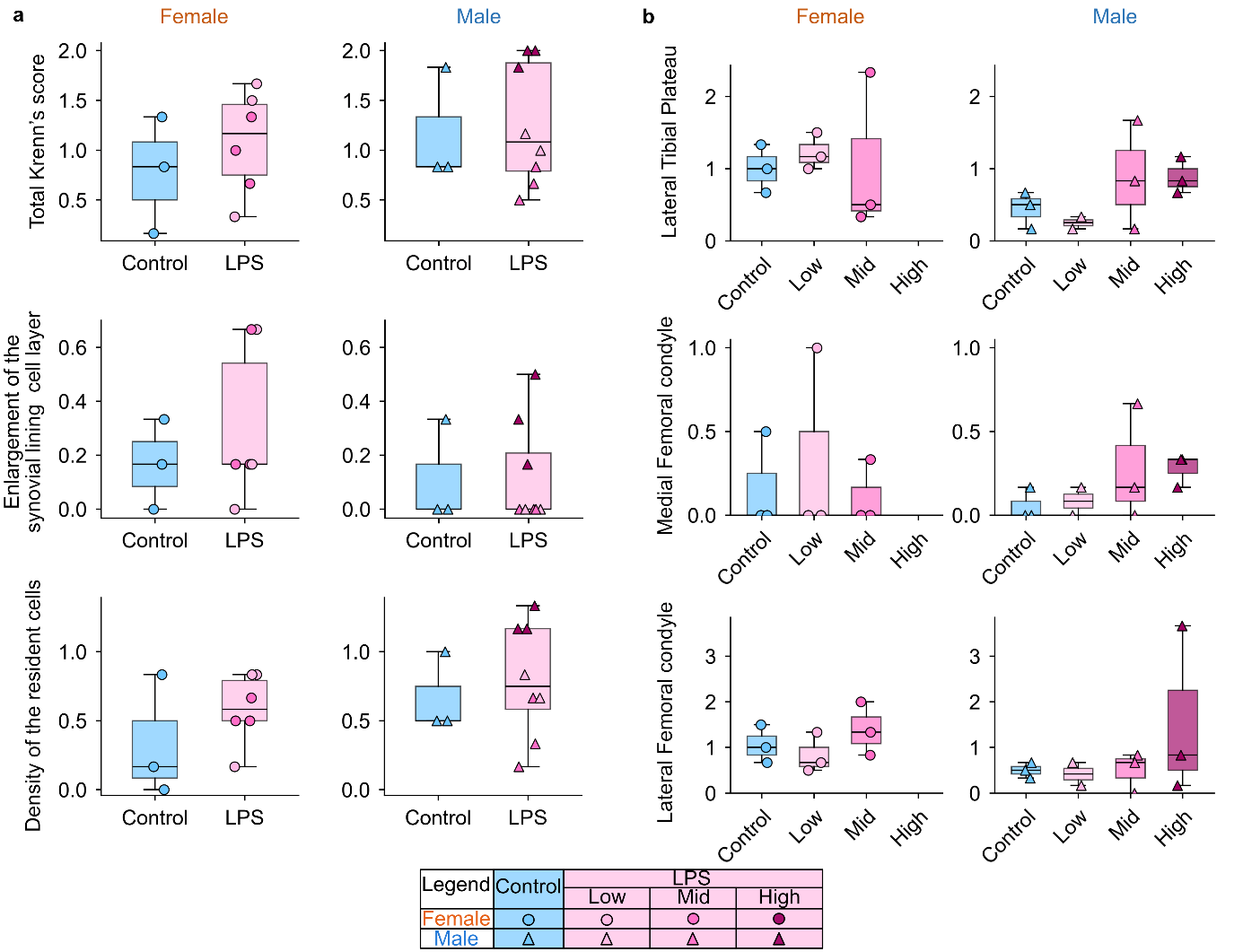

Supplementary Figure 5. (a) The Total Krenn’s synovitis score and subcategory scores. (b) Cartilage degeneration score (CDS) for the lateral tibial plateau and the lateral and medial femoral condyles. The female High group was excluded from the endpoint analysis. Box plots show the median and interquartile range; whiskers extend to the most extreme values within 1.5 × the interquartile range; symbols are individual animals (circles, female; triangles, male), with fill indicating dose group. Control, n = 3 per sex; Low, n = 3 females and 2 males; Mid, n = 3 per sex; High, n = 3 males. We compared the pooled LPS group or each LPS dose group with the sex-matched control using Student's t-test or Mann-Whitney U test, depending on the data distribution.

#### Supplementary Figure 6

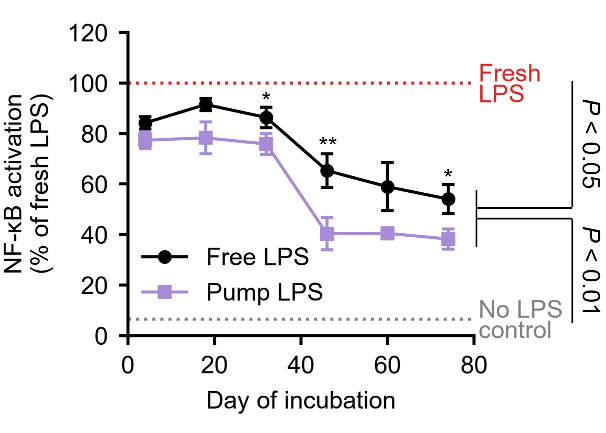

Supplementary Figure 6. Bioactivity of LPS released from osmotic pumps over time. NF-κB activation in THP-1 dual reporter cells stimulated by LPS released from the pump (Pump LPS), LPS solution incubated at 37°C (Free LPS), freshly prepared LPS solution (Fresh LPS), and saline solution (No LPS control). * P < 0.05, ** P < 0.01 compared between Free LPS and Pump LPS. Data represent as mean ± SD. N = 4 per group.
